# Enhancer synteny confers phenotypic robustness during mammalian development

**DOI:** 10.64898/2026.12.06.771626

**Authors:** Joshua A. Alcantara, Alexandria R. Cantos, Sarah E. Espinoza, Jaden Nguyen, Laurent Bianchetti, Smyan Das, Sandra H. Jacinto, Marco Osterwalder, Zeba Wunderlich, Anaïs F. Bardet, Evgeny Z. Kvon

**Affiliations:** Department of Developmental and Cell Biology, University of California, Irvine, CA 92697, USA; Department of Systems Biology, University of California, Irvine, CA 92697, USA; Institut de Génétique et de Biologie Moléculaire et Cellulaire (IGBMC), Université de Strasbourg, CNRS UMR7104, INSERM U1258, Illkirch, France; Department for BioMedical Research (DBMR), University of Bern, 3008, Bern, Switzerland; Department of Cardiology, Bern University Hospital, Bern, Switzerland; Institute of Anatomy, University of Bern, Bern, Switzerland; Department of Biology, Biological Design Center, Boston University, Boston, MA 02215, USA

## Abstract

Developmental genes are typically controlled by multiple distant-acting enhancers whose relative genomic arrangement is highly conserved across evolution. Whether this enhancer synteny is important for gene activation during development remains unclear. To address this question, we generated a series of enhancer knock-in mice with altered enhancer arrangements at the *Gli3* locus, a critical regulator of limb development. These reconfigurations included duplications and positional swaps of two limb enhancers located at -120 kb and +86 kb relative to the *Gli3* promoter. Interchanging the locations of the upstream and downstream enhancers decreased *Gli3* transcription in developing limb progenitor cells by 55%, demonstrating that enhancer synteny is essential for achieving robust *Gli3* expression. Nucleosome-resolution chromatin conformation capture on sorted limb progenitor cells revealed that relocating the enhancers caused subtle changes in 3D-chromatin enhancer interactions. Unexpectedly, none of the rearrangements altered limb morphology in knock-in mice. By contrast, in a genetic background sensitized by reduced baseline *Gli3* expression, all rearrangements caused limb abnormalities characterized by thumb bifurcation. Taken together, these results suggest that proper enhancer synteny is critical for enhancer looping and robust gene activation, providing a functional explanation for the conservation of enhancer positioning at the *Gli3* locus and potentially at other developmental loci.

## Introduction

Transcriptional enhancers are *cis*-regulatory DNA elements that drive timepoint- and cell type-specific activity of their target genes by recruiting sequence-specific transcription factors (TFs) (Furlong & Levine, 2018; Kim & Wysocka, 2023; Shlyueva et al., 2014). Developmental genes are typically regulated by many remotely located enhancers situated within megabase-scale self-interacting genomic regions (Topologically Associating Domains (TADs)), which facilitate enhancer-promoter communication (Hafner & Boettiger, 2023; Papantonis & Oudelaar, 2025; Robson et al., 2019; Yang & Hansen, 2024). Multiple enhancers can drive expression of their target gene redundantly in the same cell type or independently across different cell types of the organism, resulting in complex spatio-temporal expression of the target gene (Kvon et al., 2021; Long et al., 2016). The relative placement of developmental enhancers in relation to their target genes is remarkably conserved across evolution even between species separated by hundreds of millions of years (Engström et al., 2007; Irimia et al., 2012; Kikuta et al., 2007; Phan et al., 2025). Enhancer synteny across species points to strong purifying selection acting to preserve these complex regulatory architectures and raises a question about the functional importance of maintaining enhancer order. Recent locus-scale transgenic studies performed in mammalian cell cultures and fly embryos suggest that, contrary to the original definition of the enhancer (Banerji et al., 1981), both enhancer-promoter (E-P) distance (Friman et al., 2026; Jensen et al., 2025; Rinzema et al., 2022; Zuin et al., 2022) and relative enhancer position (Kassouf et al., 2025; Leyes Porello et al., 2026; Ordoñez et al., 2024) can influence enhancer-driven gene activation, providing a potential explanation for enhancer synteny. However, these studies relied on synthetic reporters, single-enhancer relocations or cell-culture systems, which lack the redundancy, native regulatory context and phenotypic buffering of mammalian developmental loci. It therefore remains unknown whether the conserved order of enhancers at an endogenous mammalian developmental gene is required for its activation or for robust development.

To address this question, we performed a series of limb enhancer rearrangements and replacements at the developmental *GLI family zinc finger 3* (*Gli3*) locus (**Fig. 1b**). This locus offers several advantages for performing these types of experiments. First, *Gli3* is the only gene within the 1.2 Mb TAD, eliminating the confounding effects of promoter competition upon enhancer relocation (Koska et al., 2026). Second, the *Gli3* TAD is demarcated by strong clusters of inward-oriented CTCF sites at its boundaries while lacking internal CTCF sites, thereby excluding potential confounding effects from internal loop anchors (L.-F. Chen et al., 2023; Paliou et al., 2019). Third, the *Gli3* locus has been exhaustively screened for *in vivo* enhancer activity at mid-gestation (E11.5) using 227 transgenic reporter fragments tiling the entire TAD; thus, the enhancer landscape for *Gli3* is well-characterized across all embryonic tissues, including developing limb buds (Kosicki et al., 2025; Mannion et al., 2025). Lastly, reduced *Gli3* expression in the developing limb bud leads to extra digit formation, providing a direct phenotypic readout (Hui & Joyner, 1993). In *Gli3* hypomorphic embryos, polydactyly severity correlates directly with the degree of gene dosage reduction (Lopez-Rios et al., 2012; Osterwalder et al., 2018). Altogether, these factors render *Gli3* an advantageous locus for studying enhancer synteny at an endogenous developmental locus while minimizing confounding variables.

**Figure 1.**
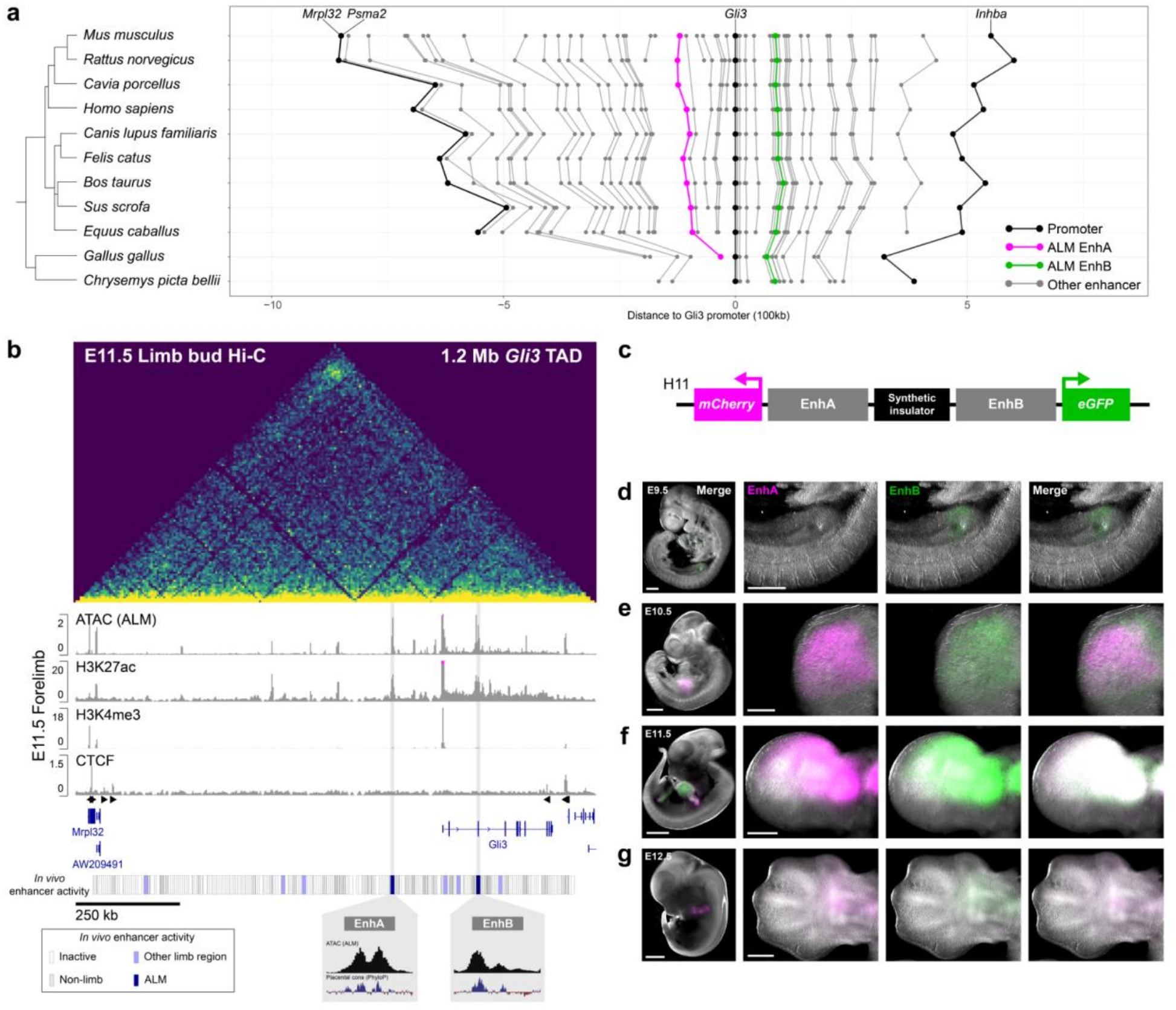
Enhancer synteny at the developmental *Gli3* locus. **(a)** Relative enhancer positions at the *Gli3* TAD in mice and 10 other amniotes. Orthologous enhancers (grey) (Kosicki et al., 2025; Mannion et al., 2025; Osterwalder et al., 2018) and promoters (black) are shown. Anterior limb mesenchyme (ALM) enhancers EnhA (magenta) and EnhB (green) are highlighted. **(b)** *Gli3* locus showing Hi-C at 5 kb resolution (Kraft et al., 2019), ATAC-seq (current study), H3K27ac ChIP-seq (Osterwalder et al., 2018), H3K4me3 ChIP-seq, CTCF ChIP-seq (Andrey et al., 2017) signals and CTCF motifs (black arrowheads). Tiles showing *in vivo* enhancer activity from VISTA Enhancer Browser (Kosicki et al., 2025; Mannion et al., 2025; Osterwalder et al., 2018) are shown below together with an expanded view of limb-active EnhA and EnhB. mm10 coordinates: chr13:14580067-15834263. **(c)** Schematic of the transgenic EnhA-*mCherry*/EnhB-*eGFP* dual-enSERT construct inserted at the H11 safe harbor locus. The synthetic insulator prevents enhancer cross-activation (Hollingsworth, Liu, et al., 2025). **(d-g)** Representative images of dual-enSERT transgenic mouse embryos in which EnhA drives mCherry and EnhB drives eGFP at different embryonic stages (E9.5-E12.5). Scale bars, 500 µm (d); 1 mm and 250 µm (e); 2 mm and 500 µm (f); 2 mm and 500 µm (g). See **Fig. S2** for EnhA and EnhB activity in hindlimbs.

Here, we focus on the two strongest known limb enhancers of *Gli3*, which drive overlapping activity in the anterior limb mesenchyme (ALM), and demonstrate that either element can functionally substitute for the other when duplicated to generate homotypic enhancer pairs. Strikingly, however, preserving the heterotypic enhancer set while swapping their relative genomic positions caused a ∼55% reduction in *Gli3* expression in the developing limb bud. We found that this decrease is explained in part by a reduction in chromatin accessibility and attenuated enhancer-promoter looping, rather than changes in TF recruitment. Despite reduced expression levels, mice carrying swapped enhancers maintained normal limb morphology, showing that this enhancer synteny is not strictly required for development. However, in a sensitized background with lower baseline *Gli3* expression, all mice with duplicated homotypic and swapped heterotypic limb enhancer pairs exhibited more severe limb defects, indicating that the correct linear arrangement of enhancers is critical for achieving wild-type expression and developmental robustness. We propose that higher-order chromatin structure imposes evolutionary constraints that preserve enhancer synteny at developmental gene loci.

## Results

### Enhancer synteny at developmental gene loci

While conserved enhancer order at developmental loci is widely recognized, prior evidence has largely relied on a small number of classic enhancers or genome-wide surveys of predicted regulatory elements (Engström et al., 2007; Harmston et al., 2017; Irimia et al., 2012; Kikuta et al., 2007). To examine the conservation of relative enhancer positioning using experimentally validated *in vivo* elements, we analyzed six well-characterized developmental gene loci harboring high numbers of confirmed mid-gestation enhancers (E10.5–E13.5): *Gli3*, *Smad3*/*Smad6, Shh*, *Shox2*, *Sox9* and *Pax6* (**Fig. 1a** and **Fig. S1**). Notably, exhaustive transgenic tiling screens at *Gli3* and *Smad3*/*Smad6* provided complete E11.5 enhancer maps for these regions (Mannion et al., 2025). Across all six loci (151 validated enhancers total), we identified 1:1 sequence orthologs in 10 amniote species spanning ∼320 million years of divergence. 61 active mouse enhancers had detectable orthologs across all 10 species, while 125 mouse enhancers had orthologs in at least 8 species (**Table S1**). Within these landscapes, nearly all orthologous enhancers (1297/1300) retained their relative genomic order, including the orthologs of all 45 mouse enhancers at the *Gli3* locus (**Fig. 1a** and **Fig. S1**). Thus, the linear arrangement of validated developmental enhancers is strictly maintained across amniote evolution at these loci, raising the question of whether this conserved order is functionally required for gene regulation.

### Distal-acting limb enhancers of *Gli3* are fully interchangeable

To functionally assess the importance of enhancer arrangement at the *Gli3* developmental locus we focused on its two limb enhancers mm1179 (EnhA) and hs1586 (EnhB). 1.6 kb EnhA is positioned 120 kb upstream of the *Gli3* promoter, within the intergenic region, while 1.6 kb EnhB resides 86 kb downstream of the *Gli3* promoter, in the third intron of *Gli3*. Both EnhA and EnhB are accessible, bear active enhancer histone modifications, and are jointly required to maintain sufficient *Gli3* expression in the ALM for normal digit patterning (**Fig. 1b**) (Osterwalder et al., 2018). Moreover, across all 227 transgenic fragments tiling the *Gli3* TAD, no other tested element exhibits robust activity in the ALM (**Fig. 1b**) (Mannion et al., 2025). We compared the relative activities of EnhA and EnhB using a quantitative transgenic reporter assay in which enhancer alleles are placed within the same transgene driving *mCherry* and *eGFP* and separated by a strong insulator (Hollingsworth, Liu, et al., 2025). Using these transgenic EnhA-*mCherry*/EnhB-*eGFP* mouse embryos, we confirmed that EnhA and EnhB drive visually indistinguishable, strongly overlapping reporter expression of comparable intensity within the ALM of both hindlimbs and forelimbs between E10.5 and E12.5 (**Fig. 1c-g** and **Fig. S2b-g**) (Osterwalder et al., 2018).

Given that both enhancers drive similar limb activities we asked if they can substitute for each other. We used CRISPR-Cas9 genome editing to generate two mouse lines; one line in which EnhB was replaced by EnhA (AA) and vice versa (BB) (**Fig. 2a**, **Fig. S3a-c** and **Methods**). We then compared these mice with homotypic enhancers (AA or BB) to mice with the wild-type heterotypic enhancer arrangement (AB) focusing on developmental limb phenotypes. Both mouse lines with homotypic enhancers displayed normal forelimb and hindlimb morphology at E18.5 (**Fig. 2b** and **Fig. S7a**). To assess if homotypic enhancers produce similar levels of *Gli3* expression in developing mouse limbs we bred the knock-in AA and BB lines with the EnhA-*mCherry*/EnhB-*eGFP* reporter background, so we could isolate ALM cells in which *Gli3* is active. We performed qPCR on mCherry+/eGFP+ double-positive ALM cells isolated by FACS from E10.5 and E11.5 mouse embryos. Across both timepoints, having homotypic enhancers did not result in significant changes in *Gli3* gene expression in ALM cells relative to the wild-type AB configuration (**Fig. 2c**). Taken together, these results show that under normal conditions EnhA and EnhB are fully interchangeable.

**Figure 2.**
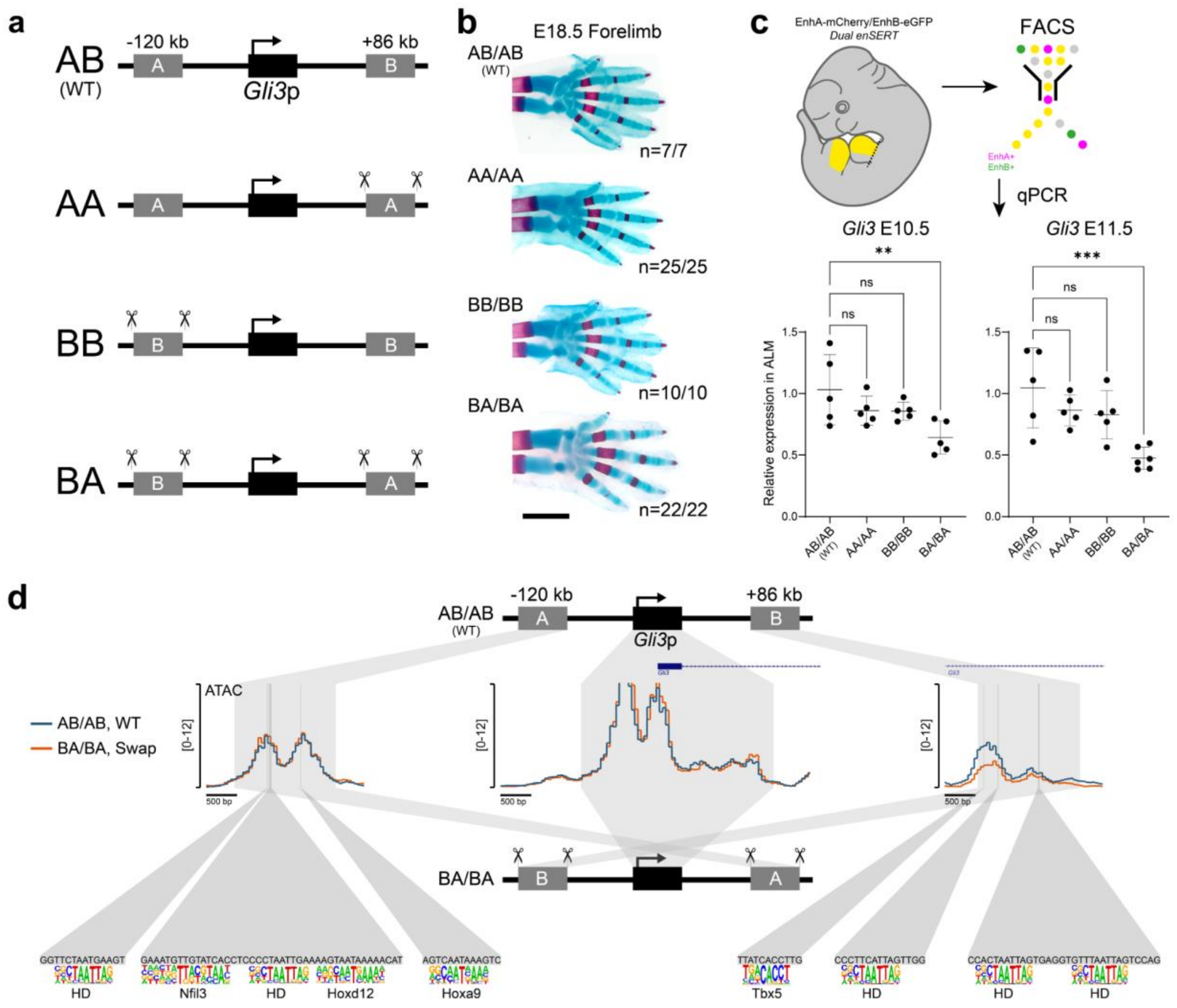
Effects of enhancer replacements on the developmental *Gli3* locus. **(a)** Schematic of enhancer knock-in mice containing different arrangements of EnhA and EnhB generated in this study (not to scale). **(b)** Corresponding skeletal preparations from homozygous wild-type (AB) and knock-in (AA, BB and BA) mice (Red, bone; blue, cartilage; n, limbs). Scale bar, 1 mm. **(c)** *Gli3* expression in sorted forelimb ALM cells from wild-type (AB/AB) and knock-in (AA/AA, BB/BB and BA/BA) mice. qPCR was performed on days E10.5 (AB/AB vs BA/BA, *P* = 0.0072) and E11.5 (AB/AB vs BA/BA, *P* = 0.0006). One-way ANOVA with Tukey’s multiple comparisons test. **(d)** ATAC-seq generated from microdissected anterior forelimbs of wild-type (AB/AB, *n* = 2) and homozygous knock-in (BA/BA, *n* = 2) mice. Tracks show ATAC-seq signals in mm10 wild-type and knock-in genomes. Grey highlights correspond to wild-type mm10 coordinates for EnhA (chr13:15342664-15344299), *Gli3*p (chr13:15462481-15465594) and EnhB (chr13:15549360-15551009). Representative TF footprints identified by scPrinter and corresponding motif logos are shown below.

### Conserved enhancer arrangement is necessary for full *Gli3* expression in the developing limb

To determine whether the relative positioning of EnhA and EnhB is functionally important, we generated enhancer-swapped knock-in mice. We used CRISPR-Cas9 genome editing in BB knock-in animals to replace the downstream EnhB element with EnhA (**Fig. 2a** and **Fig. S3a-c**). The resulting BA knock-in mouse line carries a complete set of heterotypic limb enhancers, differing from wild-type mice by only their genomic positions (**Fig. 2a**). These animals developed normally and displayed typical digit patterning in both fore- and hindlimbs (**Fig. 2b** and **Fig. S7a**). To assess transcriptional output, we isolated ALM cells by FACS from E10.5 and E11.5 enhancer-swapped BA embryos and quantified *Gli3* mRNA levels by qPCR. Inverting the native enhancer arrangement led to a significant decrease in *Gli3* expression compared to the wild-type AB configuration, showing a 38% reduction at E10.5 (*P* = 0.0072) and a 55% reduction at E11.5 (*P* = 0.0006) (**Fig. 2c**). Altogether, these findings demonstrate that the conserved relative arrangement of EnhA and EnhB is required to achieve full *Gli3* transcriptional output in ALM, although expression levels in the enhancer-swapped BA background remain above the minimal threshold required for normal limb development.

### Relocated enhancers maintain TF binding profiles

To determine how altered enhancer order affects chromatin accessibility and TF recruitment, we performed ATAC-seq on E11.5 anterior forelimb tissue from both wild-type (AB) and enhancer-swapped (BA) mice. These experiments demonstrated that relocated EnhA maintained an open chromatin profile visually indistinguishable from its endogenous state (**Fig. 2d**; *P* = ns). In contrast, EnhB accessibility signal showed an approximate 48% reduction (**Fig. 2d**, **S4b**; *P* = 1.05×10^-6^).

To map TF binding at high resolution, we used scPrinter (Hu et al. 2025), a deep-learning framework that integrates multiscale footprints into a per-nucleotide TF binding score. Unlike standard ATAC-seq coverage tracks, which summarize accessibility over broad regions, this approach resolves individual TF binding sites within EnhA and EnhB (**Fig. S4d** and **Methods**). This analysis identified prominent footprints within EnhA and EnhB corresponding to key limb-expressed TFs, including Lhx2/9, HoxA9 and HoxA/D13, across both AB and BA enhancer configurations (**Fig. S4d**). Overall, footprint density profiles remained consistent between wild-type and relocated EnhA and EnhB elements (**Fig. S4d**). Together, these findings indicate that EnhA and EnhB retain their inherent capacity to establish chromatin accessibility and recruit TFs even when positioned at a heterologous locus.

### Disrupting enhancer synteny causes changes in enhancer interactions

To determine how altering enhancer synteny impacts the spatial conformation of the locus, we performed Region Capture Micro-C (RCMC) on FACS-purified ALM cells from E11.5 wild-type (AB) and enhancer-swapped (BA) embryos, mapping physical contacts at nucleosome-level resolution (Goel et al., 2023). Unsorted E11.5 wild-type heart cells, where EnhA and EnhB remain inactive and *Gli3* is not expressed, served as a negative control. Across two biological replicates, we generated 7.4-9.1 million unique valid pairs within the 3 Mb target window per condition, achieving depth comparable to 7 billion contacts genome-wide (**Fig. S5d** and **Methods**). Previous Hi-C and Enhancer Capture Hi-C studies of the *Gli3* locus in bulk E11.5 limb tissue detected TADs and structural loops but failed to resolve discrete enhancer-promoter contacts, likely due to cellular heterogeneity and limited resolution of Hi-C methods (**Fig. 1b** and **Fig. S5b**) (Z. Chen et al., 2024; Kraft et al., 2019). Normalized RCMC maps from sorted ALM cells captured both structural 3D loops and active regulatory interactions. Although overall 3D architecture, including the 1.2 Mb *Gli3* TAD, was preserved between heart and limb tissues, subTAD dynamics closely tracked active gene transcription (**Fig. S6**). Within the *Gli3* TAD, we observed 7 loops (4 CTCF and 3 non-CTCF) in non-expressing heart cells and 12 loops (4 CTCF and 8 non-CTCF) in ALM cells (**Fig. S6**). Notably, EnhA and EnhB established the strongest intra-TAD interactions with the *Gli3* promoter (*Gli3*p) in ALM cells (**Fig. 3b-d**). These enhancer-promoter loops were absent in heart tissue, exhibiting a 2.3-fold and 2.4-fold increase in normalized contact frequency for EnhA:*Gli3*p and EnhB:*Gli3*p, respectively (**Fig. 3c**). Direct interactions between EnhA and EnhB likewise showed 2.8-fold enrichment in ALM cells relative to heart tissue (**Fig. 3c**). In summary, RCMC resolves cell-type-specific enhancer-promoter and enhancer-enhancer loops that correspond directly with the activation of EnhA and EnhB in embryonic forelimb ALM cells.

**Figure 3.**
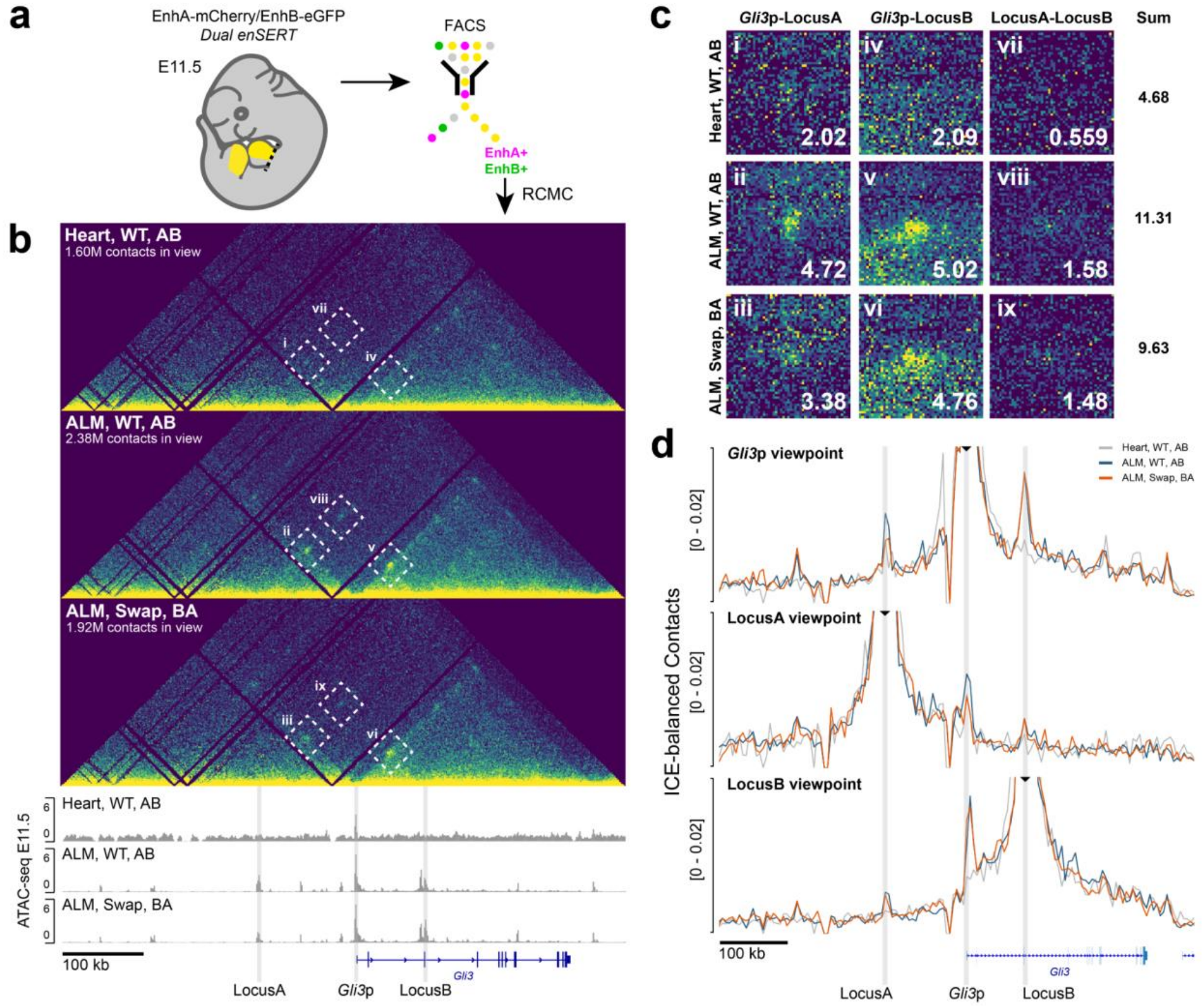
High-resolution 3D chromatin interaction profiling at the *Gli3* locus in wild-type mice and mice with swapped enhancers. **(a)** Region Capture Micro-C (RCMC) analysis conducted on mCherry+/eGFP+ forelimb ALM cells derived from E11.5 embryos with wild-type (AB, *n* = 2) or swapped (BA, *n* = 2) enhancer configurations, alongside E11.5 wild-type heart tissue (AB, *n* = 2) serving as a negative control. **(b)** Normalized contact maps spanning the 700 kb region surrounding the *Gli3* promoter (mm10 coordinates: chr13:15098982-15798982; ICE-balanced, 1 kb resolution) reveal targeted enrichment of LocusA-*Gli3*p, LocusB-*Gli3*p, and LocusA-LocusB interactions in ALM cells. Displayed contacts reflect total pre-balancing window counts. Corresponding ATAC-seq tracks are provided underneath (heart ATAC-seq adapted from (Gorkin et al., 2020)). **(c)** 50 kb zoomed-in views centered on contact foci between *Gli3*p-LocusA, *Gli3*p-LocusB and LocusA-LocusB (corresponding to subregions i–ix in **b**). Values represent ICE-balanced contact frequencies (10^-4^) evaluated at 250 bp resolution and averaged within a 3 kb radius surrounding the loop anchors. **(d)** Virtual 4C contact profiles anchored at the *Gli3* promoter (*Gli3*p), LocusA, and LocusB (ICE-balanced, 5 kb resolution; matching coordinates in **b**).

To evaluate how altering enhancer order affects local chromatin contacts independent of sequence identity, we defined the endogenous -120 kb upstream and +86 kb downstream integration sites as LocusA and LocusB, respectively, regardless of which enhancer occupies each position. Comparing pairwise contacts in enhancer-swapped (BA) versus wild-type (AB) embryonic forelimbs revealed a 28.3% decrease in LocusA–Gli3p contacts (now occupied by EnhB) and a 5.3% decrease in LocusB–Gli3p contacts (now occupied by EnhA), accompanied by a 6.3% decrease in LocusA–LocusB contacts (**Fig. 3b-d**). Overall, these results indicate that disrupting enhancer synteny causes subtle changes in enhancer-promoter chromatin architecture during development.

### Disrupting enhancer synteny produces discernible phenotypes on a sensitized genetic background

Given the apparent contradiction between reduced *Gli3* expression, perturbed chromatin architecture, and normal limb morphology following enhancer reconfigurations, we hypothesized that conserved enhancer synteny provides developmental robustness under genetic stress. To test this, we evaluated the phenotypic consequences of EnhA and EnhB reconfigurations in a sensitized genetic background carrying a heterozygous *Gli3* deletion. Using CRISPR-Cas9, we targeted exon 1 of *Gli3* to generate a null allele (Δ*Gli3*) that mirrors the reduced gene-dosage effects of classical mutant models (Hui & Joyner, 1993; Osterwalder et al., 2018) (**Fig. S3d**). We then generated compound heterozygous mice carrying homotypic or enhancer-swapped alleles on one chromosome and the Δ*Gli3* null allele on the homologous chromosome (**Fig. 4a**). To quantify polydactyly severity in E18.5 mice, we measured the length of the bifurcated first digit normalized to the length of the second digit (relative bifurcation length; **Fig. 4b**, **Table S3** and **Methods**). Notably, in this sensitized single-copy *Gli3* context, mice with homotypic (AA and BB) and swapped (BA) enhancer configurations displayed anterior digit bifurcation well beyond the mild thumb splitting observed in Δ*Gli3* heterozygotes (**Fig. 4a,b**). In forelimbs, having two copies of EnhA (AA/Δ*Gli3*) increased relative bifurcation length by 33.9% compared to AB/Δ*Gli3* controls (*P* = 1.80×10^-8^; **Fig. 4b**), whereas having two copies of EnhB (BB/Δ*Gli3*) or swapping the enhancers (BA/Δ*Gli3*) increased it by 66.6% and 72.7%, respectively (*P* < 1.00×10^-15^ for both; **Fig. 4b**). Similarly, in hindlimbs, AA/Δ*Gli3* and BA/Δ*Gli3* mice exhibited 2.85-fold (*P* = 2.36×10^-13^) and 2.96-fold (*P* = 9.28×10^-12^) increases in relative bifurcation length over AB/Δ*Gli3* controls, respectively, while BB/Δ*Gli3* hindlimbs were indistinguishable from controls (*P* = ns; **Fig. S7b**). This increased polydactyly severity aligns with the sharper drop in *Gli3* transcript levels in enhancer-swapped anterior forelimb mesenchyme compared to homotypic configurations (**Fig. 2c**). Together, these findings indicate that although the relative placement of these limb enhancers appears dispensable under unperturbed conditions, it is required to ensure phenotypic canalization during developmental stress.

**Figure 4.**
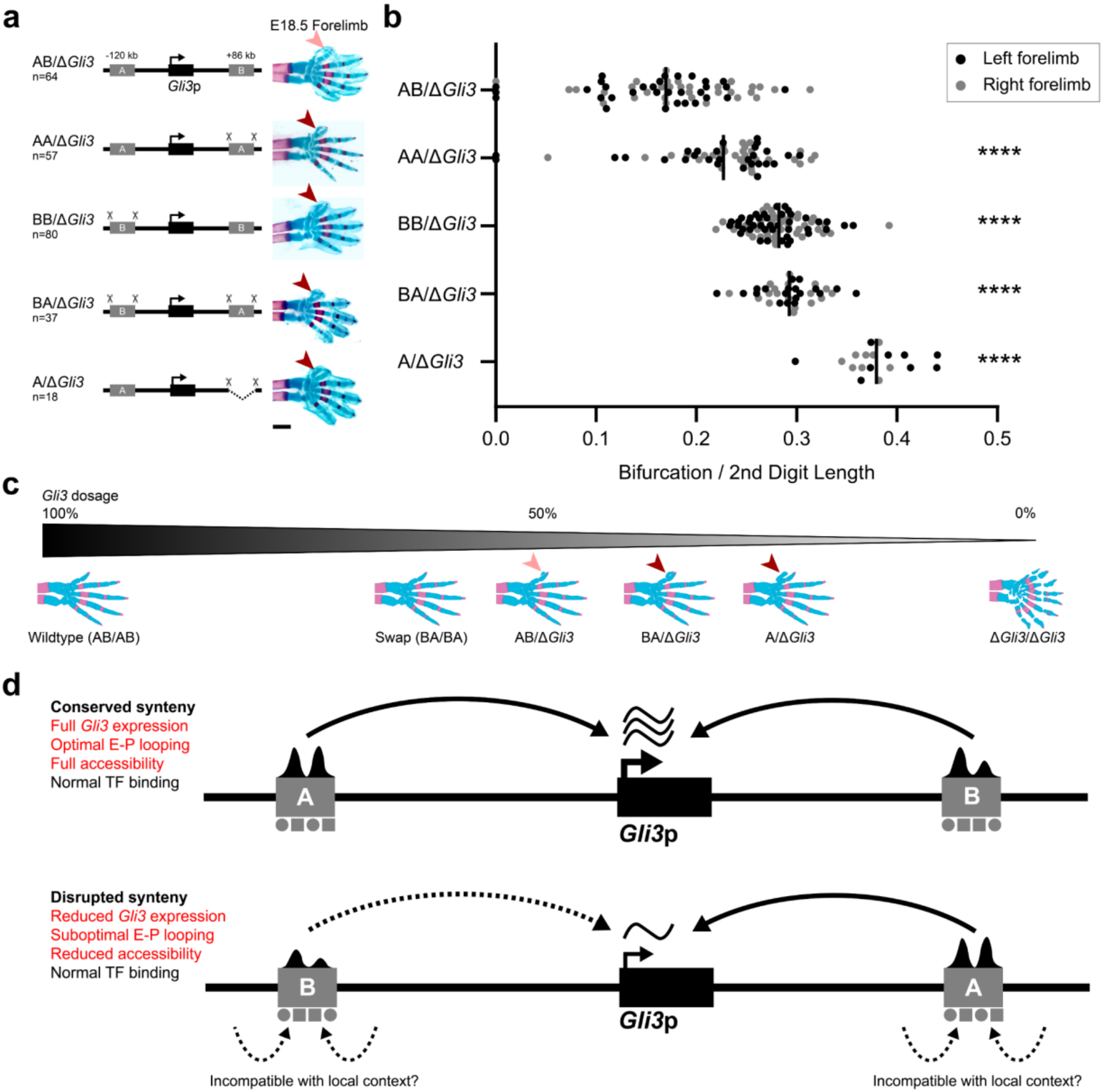
Phenotypic impact of altered *Gli3* enhancer synteny in a genetically sensitized context. **(a)** Phenotypic characterization of limb development in enhancer knock-in lines carrying distinct EnhA and EnhB configurations on a sensitized Δ*Gli3* background (the Δ*Gli3* allele is omitted for clarity; schematics are not to scale). Skeletal preparations are depicted alongside (red, bone; blue, cartilage; n, represents independent biological limb replicates; scale bar, 1 mm). Arrowheads mark mild (pink) or severe (red) digit 1 bifurcation. **(b)** Quantitative assessment of digit 1 bifurcation normalized to the length of the second digit. Statistical significance was determined using one-way ANOVA with Tukey’s post-hoc multiple comparisons test (****, *P* < 0.0001). **(c)** Overview of observed limb phenotypes across the engineered enhancer strains, accompanied by diagrams illustrating the phenotypic spectrum associated with varying estimated *Gli3* expression levels. **(d)** Proposed model demonstrating that conserved enhancer synteny at the *Gli3* locus is required to maintain maximal transcriptional output and ensure normal limb morphogenesis.

## Discussion

The conserved synteny of genetic elements often reflects structural or functional constraints that restrict their reorganization in evolution. A hallmark example is found within Hox gene clusters, where the collinear arrangement of genes and intervening regulatory elements dictates the temporal and spatial order of Hox gene activation along the embryonic anterior-posterior axis via a progressive wave of epigenetic chromatin opening (Lee et al., 2006; Soshnikova & Duboule, 2009). Beyond multi-gene clusters, individual developmental genes and their cognate *cis*-regulatory landscapes are likewise preserved as intact, syntenic genomic blocks across extensive evolutionary distances (**Fig. 1a** and **Fig. S1a-e**) (Kikuta et al., 2007; Santagati et al., 2003). Such tight preservation suggests that purifying selection maintains the relative arrangement of regulatory elements to ensure precise spatiotemporal control of gene expression. In this study, we present *in vivo* evidence that conserved enhancer synteny at the *Gli3* locus is essential for developmental robustness. While mice with reconfigured enhancer arrangements show normal limb morphology under normal conditions, they display a reduction in *Gli3* gene transcription and disrupted 3D chromatin architecture in the developing limb mesenchyme. These defects cause more pronounced limb phenotypes in a genetically sensitized background compared with mice carrying the wild-type enhancer arrangement.

The reduction in *Gli3* limb expression detected in enhancer-swapped mice appears to be driven primarily by the disruption of relative enhancer position, rather than by alterations in enhancer-promoter distance (Jensen et al., 2025; Leyes Porello et al., 2026; Zuin et al., 2022) or changes in overall enhancer composition (Kvon et al., 2021; Osterwalder et al., 2018; Waymack et al., 2020). Several key observations support this conclusion. First, regarding enhancer-promoter distance: in AA mice, although the slightly stronger EnhA element is relocated ∼34 kb closer to the promoter, it nevertheless produces a more severe polydactyly phenotype in forelimbs on a sensitized background, an effect that is even more pronounced in hindlimbs and reflects reduced *Gli3* expression levels (**Fig. 4b**, **Fig. S7b** and **Fig. 2c**). Second, regarding composition: studies in *Drosophila* demonstrate that homotypic enhancers buffer transcriptional inputs less efficiently than heterotypic pairs of shadow enhancers (Waymack et al., 2020), which may partially explain why mice harboring homotypic enhancers (AA or BB) exhibit more severe developmental phenotypes than wild-type heterotypic controls. Yet, mice carrying the swapped heterotypic enhancer set (BA)—where only synteny is disrupted—still display a more severe developmental phenotype than wild-type heterotypic controls. Collectively, these findings suggest that in BA mice the disruption of enhancer synteny, rather than changes in distance (proximal vs. distal) or element composition (homotypic vs. heterotypic), likely underlies the observed decrease in *Gli3* transcriptional output and increased phenotypic severity.

What other genomic factors constrain enhancers from rearranging? An intragenic enhancer like EnhB may depend on active gene transcription to maintain accessibility and enhancer-promoter contacts, as transcription-induced torsional stress displaces nucleosomes ahead of transcribing Pol II (Teves & Henikoff, 2014). Relocating EnhB to an inactive intergenic locus could thus impair its activity. However, this mechanism does not explain why relocating EnhA downstream similarly increases limb phenotype severity. An alternative constraint on enhancer position involves neighboring *cis*-regulatory sequence context. Although comprehensive tiling of the *Gli3* locus revealed no additional ALM-active limb enhancers, multiple ALM-accessible regions exist that lack classical enhancer activity in the limb (**Fig. 1b**). Emerging evidence suggests that non-canonical, distally located accessible regions can serve as facilitators to support and boost enhancer function (Blayney et al., 2023; Brosh et al., 2023). Repositioning enhancers may uncouple them from these local enhancer-specific facilitators, reducing functional synergy (**Fig. 4d**). Thus, the reduction in expression and looping resulting from synteny disruption could reflect the loss of cooperative interactions with these non-enhancer elements. Determining the precise genomic factors that constrain enhancer synteny and assessing the generality of this requirement will require further functional dissection of *Gli3* and other developmental loci. Nonetheless, our findings establish that altering enhancer synteny while keeping enhancer composition intact leads to developmental defects, offering a clear functional rationale for the evolutionary conservation of relative enhancer placement.

## Acknowledgments

We thank the members of the Transgenic Mouse Facility and the Genomics Research and Technology Hub at the University of California, Irvine for their technical support. We also acknowledge the Institute for Immunology and Sue & Bill Gross Stem Cell Research Center for providing technical assistance with cell sorting. We thank members of the Kvon lab for editing suggestions on this manuscript. This work was supported by National Institutes of Health grants DP2GM149555, R01HD115268, U54OD039864 (to E.Z.K.) and F31HD118819 (to J.A.A.). The work was also supported by the Department of Education Graduate Assistance in Areas of National Need (to J.A.A.). M.O. was supported by SNSF project grant #10008859. The content is solely the responsibility of the authors and does not necessarily represent the official views of the National Institutes of Health.

## Author contributions

J.A.A. and E.Z.K. conceived the study with input from Z.W. and M.O. J.A.A., S.H.J. and A.R.C. performed mouse knock-in and molecular cloning experiments. J.A.A. performed RCMC experiments and analysis with assistance from S.E.E. J.A.A. performed ATAC-seq and whole-genome sequencing experiments and analyses. A.F.B. and L.B. performed scPrinter analysis. J.A.A. and A.R.C. performed qPCR experiments and analyses. J.A.A., A.R.C., J.N. and S.D. performed skeletal staining experiments. J.A.A. and E.Z.K. wrote the manuscript with input from all authors.

## Competing interests

The authors declare no competing interests.

## Methods

### Ethics statement

All animal care and experimental protocols complied with standards set by the National Institutes of Health and the Guide for the Care and Use of Laboratory Animals. Procedures were approved by the Institutional Animal Care and Use Committee at the University of California, Irvine (protocols AUP-23-005 and AUP-26-001).

### Cloning of homology-directed repair (HDR) templates

HDR constructs designed for targeted knock-in of EnhA and EnhB were generated following previously described methods (Kvon et al., 2020; Osterwalder et al., 2022). Enhancer elements (1.6 kb) alongside locus-matched 2.5–2.7 kb left and right homology arms were amplified from mouse genomic DNA (Promega, G309A) using Q5 High-Fidelity DNA Polymerase (NEB, M0491) and custom-designed primers (IDT). Vector backbones (Addgene, 139098) and enhancer sequences were amplified using primers with overhangs (IDT) incorporating 26 bp tails homologous to the flanking arms. DNA fragments were combined via Gibson assembly (Gibson et al., 2009) and introduced into One Shot electrocompetent *E. coli* cells (Invitrogen, C4040) through electroporation. Plasmid DNA extracted using Midiprep kits (Qiagen, 12143) was verified by restriction enzyme mapping and full-length Oxford Nanopore sequencing (Plasmidsaurus). Dual-enSERT vectors targeted to the H11 locus were constructed using a previously established template plasmid (Hollingsworth, Liu, et al., 2025). Before microinjection, HDR templates were linearized and end-labeled with biotin using Q5 High-Fidelity DNA polymerase and 5’-biotinylated primers (IDT) (Hollingsworth, Liu, et al., 2025).

### Mouse colony maintenance

Standard housing conditions (19–23°C, 40–60% humidity, and a 12-hour light/dark cycle) were maintained for all FVB mice, which had *ad libitum* access to food and water.

### Generation and validation of knock-in and knock-out mouse strains

Knock-in and knock-out lines were generated via CRISPR-Cas9 pronuclear microinjection into FVB zygotes using previously published protocols (Hollingsworth, Liu, et al., 2025; Kvon et al., 2020; Osterwalder et al., 2022). Standard injection mixes were prepared in injection buffer (10 mM Tris, pH 7.5; 0.1 mM EDTA) containing 20 ng/μl Cas9 protein (IDT), 50 ng/μl pooled sgRNAs (IDT), and 1 ng/μl linearized, biotin-labeled HDR template. Previously published sgRNA sequences were used to target the H11 safe-harbor locus (Osterwalder et al., 2022) and the *Gli3* genomic locus (Osterwalder et al., 2018). For initial screening, genomic DNA was extracted from ear punch biopsies lysed in DirectPCR reagent (Viagen, 102-T) with Proteinase K (Roche, 03115844001). Genotyping PCR reactions were carried out using Platinum *Taq* DNA Polymerase High Fidelity (Invitrogen, 11304011) or Phusion High-Fidelity DNA Polymerase (Thermo Scientific, F631L). Targeted integration was confirmed using locus-specific primers (IDT) flanking the left and right homology junctions (**Fig. S3a** and **Table S2**). Full-length construct insertion and sequence accuracy were confirmed through Sanger sequencing (Retrogen, Genewiz) and long-read Oxford Nanopore sequencing (Plasmidsaurus) of PCR fragments. Correct knock-ins were also confirmed by whole-genome sequencing (Plasmidsaurus) (**Fig. S3c**).

### Embryo collection and imaging

Timings for E9.5–E12.5 embryo collections were determined by checking for the presence of a vaginal plug on the morning of E0.5. Pregnant dams were euthanized humanely in compliance with IACUC-approved protocols. Embryos were microdissected in ice-cold PBS (Cytiva, SH30256.01) and imaged using a Discovery.V8 stereomicroscope (Zeiss) equipped with an Axiocam 202 camera (Zeiss). Transmitted light was supplied by a CL1500 illuminator (Zeiss), while fluorescence excitation at 488 nm and 555 nm was generated using an X-Cite Xylis light source. Acquisition, processing, and export of image data were managed using Zen Blue 3.2 software (Zeiss). To prevent spectral bleedthrough during fluorescence acquisition of heart and limb structures, limb buds were microsurgically excised from the trunk and imaged independently. Fluorescence levels were quantified following established protocols (Hollingsworth, Liu, et al., 2025). In brief, raw .czi image files were processed in FIJI (Schindelin et al., 2012) to extract mean signal intensities from regions of active enhancer expression as well as negative control tissues (heart). Local background signal was estimated and subtracted using in-frame non-expressing regions (branchial arch and posterior limb bud).

### Fluorescence-Activated Cell Sorting (FACS)

Midbrains, hearts or forelimb buds were harvested from E10.5 or E11.5 embryos carrying homozygous enhancer knock-in (AA, BB, and BA) and EnhA-*mCherry*/EnhB-*eGFP* dual-enSERT alleles. Gating parameters were defined using mCherry-/eGFP- negative control cells obtained from midbrain tissue. Enzymatic dissociation of isolated tissues was conducted on a ThermoMixer C (Eppendorf) at 37°C for 15 min at 800 RPM using a mixture of 0.2 U/µL collagenase II (Gibco, 17101015) and 0.1% pronase (Roche, 10165921001) in PBS, accompanied by gentle pipetting every 5 min. Digestion was halted by adding 10% FBS (Gibco, A5209501), followed by centrifugation at 500 × g for 5 min at 4°C. Cell pellets were resuspended in PBS supplemented with 1% BSA (Sigma, A6003) and 5 mM EDTA (Invitrogen, AM9260G), passed through a 70 µM cell filter (SP Bel-Art, 136800070), and diluted to 1 × 10^6^ cells/mL. Isolation of double-positive mCherry+/eGFP+ cell populations was performed on an SH800S Cell Sorter (Sony). Sorted E11.5 forelimb bud cells for RCMC were collected into 1% BSA solution, crosslinked, snap-frozen in liquid nitrogen, and kept at -80°C in accordance with established procedures (Goel et al., 2023). Alternatively, sorted E10.5 or E11.5 forelimb bud cells for qPCR analysis were isolated directly in RNA Protect Tissue Reagent (Qiagen, 76104) and stored at -80°C.

### Region Capture Micro-C

RCMC was performed on wild type E11.5 heart tissue and sorted ALM cells from wild-type (AB) and enhancer-swapped (BA) mice (Goel et al., 2023) with several modifications. Following MNase digestion, end repair, and proximity ligation, total genomic DNA was isolated using the DNeasy Blood & Tissue Kit (Qiagen, 69504). Electrophoresis was performed to visualize proximity-ligated dinucleosomal DNA, which was subsequently gel-extracted using the QIAquick Gel Extraction Kit (Qiagen, 28704). Region capture covering a 3 Mb window (chr13:13805513-16804862) was performed using the SureSelect Max DNA Library Prep Kit (Agilent). MBS-free adapter ligation was carried out in solution on proximity-ligated dinucleosomal DNA according to SureSelect Max protocols prior to streptavidin pulldown and wash steps (Z. Chen et al., 2024). Nine cycles of pre-capture library amplification were performed directly on streptavidin bead-bound fragments to index each sample and replicate with UDI primer barcodes. Custom biotinylated RNA probes tiling the capture window at 1x coverage (with repetitive elements masked) were hybridized overnight, followed by 12 cycles of post-capture amplification. Library fragment size distributions after digestion, ligation, and preparation were evaluated on a TapeStation using D1000 ScreenTapes (Agilent). Paired-end 150 bp sequencing was conducted on an Illumina NovaSeq X platform, yielding ∼1.5–2 billion PE reads per sample. Data analysis was performed using established RCMC pipelines (Goel et al., 2023). Reads were mapped to either the wild-type mm10 genome (AB) or a modified mm10 assembly containing the swapped enhancers (BA). From whole-genome .cool contact matrices generated at 250 bp resolution, sub-matrices were extracted to retain only pairwise interactions within the 3 Mb capture window. Direct contacts between bins internal to both EnhA and EnhB were masked to eliminate ambiguity between endogenous chromosome 13 *Gli3* locus signals and chromosome 11 dual-enSERT transgene integration signals. Masked, subsetted matrices were coarsened and normalized via Iterative Correction and Eigenvector decomposition (ICE) (Imakaev et al., 2012) using cooler zoomify (Abdennur & Mirny, 2020) to yield multi-resolution .mcool files (Goel et al., 2023). Interaction heatmaps were visualized with 3D Genome Browser 2.0 (Yu et al., 2026). Chromatin loops were annotated from merged biological replicates. Loops whose anchors overlapped with at least one CTCF binding site were annotated as CTCF loops; all remaining interactions were classified as non-CTCF loops. Virtual 4C profiles were generated with CoolBox (Xu et al., 2021), and stratum-adjusted correlation coefficients (SCCs) were calculated from capture-region .mcool matrices using HiCRep (Lin et al., 2021).

### Omni-ATAC-seq

Anterior forelimb bud cells (AB and BA) were manually dissected from E11.5 embryos without EnhA-*mCherry*/EnhB-*eGFP* dual-enSERT reporters. Cells were dissociated according to the procedure described above without cell sorting. Preparation of cells was performed according to published protocols (Corces et al., 2017) to a final count of 1×10^5^ cells per sample. 150 bp PE sequencing was performed on NovaSeq X Plus (Illumina) to a depth of approximately 100-160 million PE reads per sample. Adapter detection and trimming was performed using fastp --detect_adapter_for_pe (S. Chen et al., 2018). Adapter-trimmed reads were aligned either to the wild-type (AB) mm10 genome or a custom mm10 genome with swapped (BA) enhancers with the following Bowtie2/2.5.1 (Langmead & Salzberg, 2012) parameters: --very-sensitive --no-mixed --no-discordant -I 10 -X 700 -p 40 -q --local. Peak calling was performed using MACS2 (Zhang et al., 2008). Bedtools (Quinlan, 2014) was used to determine which peaks were reproducible between replicates; then, a counts matrix was generated from the union peak set across wild-type (AB) and swapped (BA) conditions. Statistical testing of differential accessibility was performed using DESeq2 (Love et al., 2014). TF binding scores were obtained with seq2PRINT as implemented in scPrinter (Hu et al., 2025). A seq2PRINT model was trained on bias-corrected multiscale footprints of each ATAC-seq sample within peak regions. Nucleotide-level sequence attribution scores from the count and footprint reads were then converted into TF binding scores with the pretrained TFBS model and exported as bigWig tracks. Transcription factor motifs and PWM logos were obtained from HOMER (Heinz et al., 2010) with human transcription factor motif names converted to their mouse orthologs using Orthogene (Schilder et al., 2026). Transcription factors were filtered for E11.5 anterior and central limb bud expression in bulk RNA-seq (GSE299698) (Hollingsworth, Chen, et al., 2025) and cross-referenced with RNA *in situ* hybridization data from the EMBRYS gene expression database, Systems BioMedicine Laboratory, Institute of Science Tokyo (Science Tokyo), Tokyo, Japan. E11.5 heart ATAC-seq (*n* = 2) was obtained from ENCODE accession ENCSR820ACB (Gorkin et al., 2020).

### Hi-C

E11.5 whole-limb bud Hi-C (*n* = 3) was obtained from GEO accession GSE116791 (Kraft et al., 2019). E11.5 whole-limb bud Enhancer Capture Hi-C (*n* = 2) was obtained from GEO accession GSE217078 (Z. Chen et al., 2024).

### ChIP-seq

Chromatin immunoprecipitation sequencing (ChIP-seq) data from whole-limb and heart tissues were obtained from publicly available datasets. E11.5 forelimb H3K27ac ChIP-seq (*n* = 2, GSE93730) (Osterwalder et al., 2018); H3K4me3 (*n* = 2) and CTCF (*n* = 2) ChIP-seq (GSE84795) (Andrey et al., 2017). CTCF motif annotations were obtained from the UCSC JASPAR Transcription Factor Binding Site Database using a cutoff of *P* ≤ 10^-5^ (Ovek Baydar et al., 2026).

### qPCR

RNA isolation was performed on E10.5 or E11.5 mCherry+/eGFP+ populations using the RNeasy Kit (Qiagen, 74104) with on-column DNase (Qiagen, 79256) digestion. cDNA generation was performed using the Protoscript First Strand cDNA Synthesis Kit (New England Biolabs, E6300). Quantitative PCR was performed using iTaq Universal SYBR Green Supermix (Bio-Rad, 1725121) on the CFX Duet Real-Time PCR System (Bio-Rad). *Gli3*-targeting primers (IDT) were designed spanning exons 2 to 3. *Actb* housekeeping control primers were obtained from (Osterwalder et al., 2018) (**Table S2**). Values are reported as 2^-ΔΔCq^ (Schmittgen & Livak, 2008), normalized to *Actb*.

### Skeletal staining and quantification

Alcian blue (Sigma, A3157) and Alizarin red (Sigma, A5533) skeletal staining of E18.5 mouse embryos was performed according to published protocols (Kvon et al., 2016, 2020; Ovchinnikov, 2009). Dissection and imaging of stained limb skeletons was performed using a Stemi 508 Stereoscope (Zeiss) with an Axiocam 208 (Zeiss). Image capture, processing and export was performed using Zen Blue 3.2 (Zeiss). Measurements were performed using FIJI (Schindelin et al., 2012).

Consistent with previous work at the *Gli3* locus (Osterwalder et al., 2018), we observed a range of polydactyly phenotypes corresponding with the putative dosage of *Gli3* during limb development (**Fig. 4c**). Only in heterozygous Δ*Gli3* embryos (AB/Δ*Gli3*)—putatively, a 50% *Gli3* dosage—did minor bifurcation phenotypes emerge, visible as a cartilaginous condensate anterior to the first digit (**Fig. 4a,b, S7b**). If a bifurcated digit was observed, the length of the cartilage was measured from the distal tip to its proximal terminal. The length of the second digit of the forelimb remained stable regardless of genotype, allowing us to use this feature as an internal normalization factor to account for biological variation in embryo size. The second digit length was measured from the distal tip to the proximal ossification boundary of the first phalanx. Values are reported as (bifurcation length / 2nd digit length). Digit measurements were performed without blinding to genotype.

### Synteny analysis

*In vivo* enhancers for each developmental gene locus were curated from the VISTA Enhancer Browser (Kosicki et al., 2025) and several published datasets (Amano, 2020; Gonen et al., 2018; Ichiyama-Kobayashi et al., 2024; Jeong et al., 2008; Lettice et al., 2003; Sagai et al., 2019; Tsukiji et al., 2014; Yao et al., 2016). Anchor promoter coordinates were acquired from the Eukaryotic Promoter Database (EPD) (Meylan et al., 2020). Anchor promoters with insufficient homology during liftOver were reintroduced manually from RefSeq coordinates (Goldfarb et al., 2025). UCSC liftOver (Casper et al., 2026; Hinrichs et al., 2006) was used to transfer element coordinates between the mouse assembly (mm10) and 10 other amniote assemblies with publicly available .over.chain.gz files. 10% of bases were required to remap between assemblies for successful liftOver. Orthologous enhancers were defined as successfully lifted elements that remained within 3 Mb of the developmental gene promoter anchor. The complete list of *cis*-regulatory elements and orthologs are available in **Table S1**. Plots were generated using ggplot2 (https://ggplot2.tidyverse.org/) in R version 4.6.1.

## Statistical analysis and reproducibility

Analyses were performed using Python (version 3.12.15), R (version 4.6.1), Excel (Microsoft, version 2608) and GraphPad Prism (Dotmatics, version 11.0.2). P-values below the threshold of 0.05 were considered significant. All sequencing experiments were performed in biological replicates.

## Data availability

Data generated for this study are available in Gene Expression Omnibus (GEO) under accession numbers GSE354814 and GSE354816.

## Supplementary Figures

**Supplementary Figure 1:**
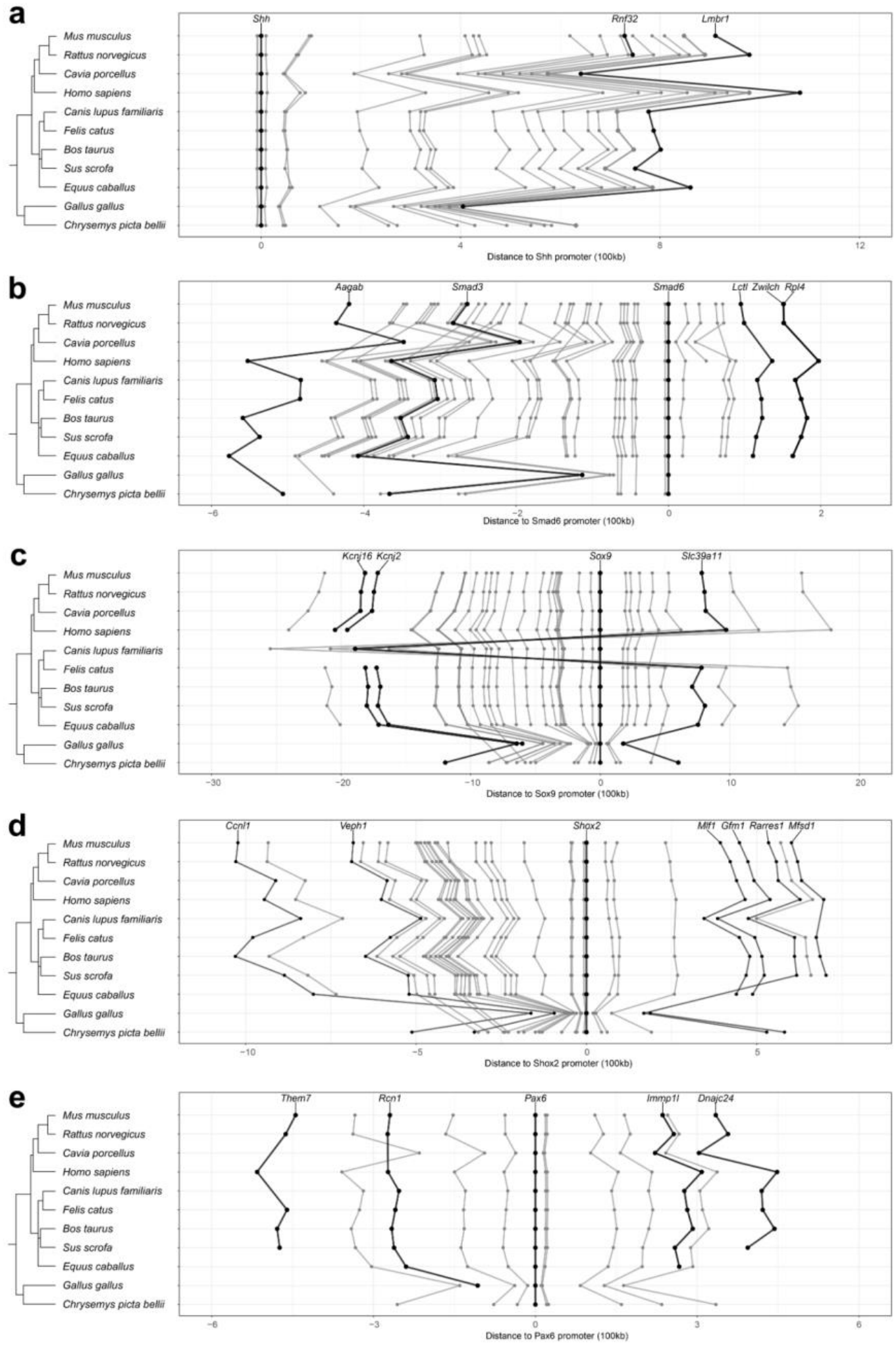
Relative enhancer and promoter positions at developmental gene loci across 320 million years of evolution. Orthologous enhancer and promoter positions in 10 amniotes are shown for: **(a)** *Shh* (Amano, 2020; Jeong et al., 2006; Lettice et al., 2003; Sagai et al., 2019; Tsukiji et al., 2014; Yao et al., 2016), **(b)** *Smad6* (Mannion et al., 2025), **(c)** *Sox9* (Gonen et al., 2018; Ichiyama-Kobayashi et al., 2024), **(d)** *Shox2* (Abassah-Oppong et al., 2024) and **(e)** *Pax6* (Ypsilanti et al., 2021) loci. Active enhancers not associated with a primary study were obtained from the VISTA Enhancer Browser (Kosicki et al., 2025). Coordinates for orthologous enhancers (grey) and promoters (black) were identified by liftOver from the mm10 genome to 10 other amniotes.

**Supplementary Figure 2:**
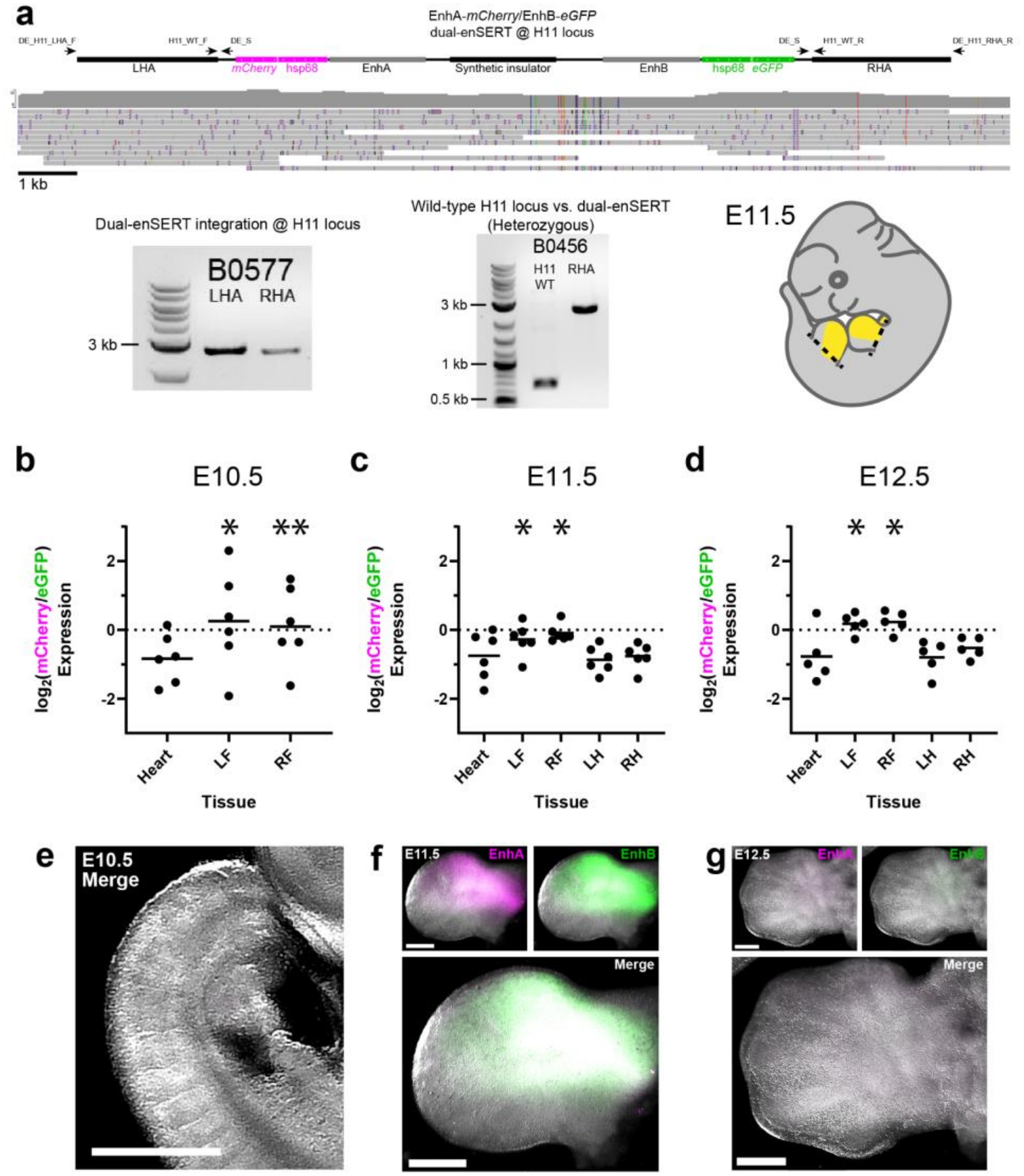
Quantitative comparison of EnhA and EnhB limb enhancer activities. **(a)** Diagram of the dual-enSERT reporter construct targeted to the H11 safe harbor locus, in which EnhA drives *mCherry* expression and EnhB drives *eGFP* expression. A synthetic insulator element prevents cross-talk between enhancers and non-cognate promoters. Primer pair locations for genotyping are indicated by arrows. Construct integration was validated by long-read whole-genome sequencing visualized in IGV (mm10 coordinates: chr11:3242051-3258850). Gel electrophoresis images demonstrate targeted integration of the dual-enSERT left and right homology arms at H11 (left) and resolution of wild-type versus dual-enSERT alleles (center). E11.5 mouse embryo diagram indicating the forelimb and hindlimb tissues microdissected for imaging and quantification (right). **(b-d)** Quantification of mCherry and eGFP fluorescence signals across embryonic stages E10.5 **(b)**, E11.5 **(c)**, and E12.5 **(d)**. To normalize for intrinsic fluorophore intensity differences, baseline Hsp68 promoter activity in the embryonic heart was used as a negative control (Hollingsworth, Liu, et al., 2025; Kvon et al., 2020). LF, left forelimb; RF, right forelimb; LH, left hindlimb; RH, right hindlimb. Statistical significance was evaluated using a paired two-sided t-test comparing heart and limb tissues (ns, *P* > 0.05; *, *P* ≤ 0.05; **, *P* ≤ 0.01). **(e)** Representative images of hindlimb buds showing: **(e)** High-magnification view of the E10.5 hindlimb field (from Fig. 1e) confirming the absence of detectable mCherry or eGFP signal (scale bar, 1 mm); **(f)** Dissected E11.5 hindlimb bud (scale bar, 500 µm); and **(g)** Dissected E12.5 hindlimb bud (scale bar, 500 µm).

**Supplementary Figure 3:**
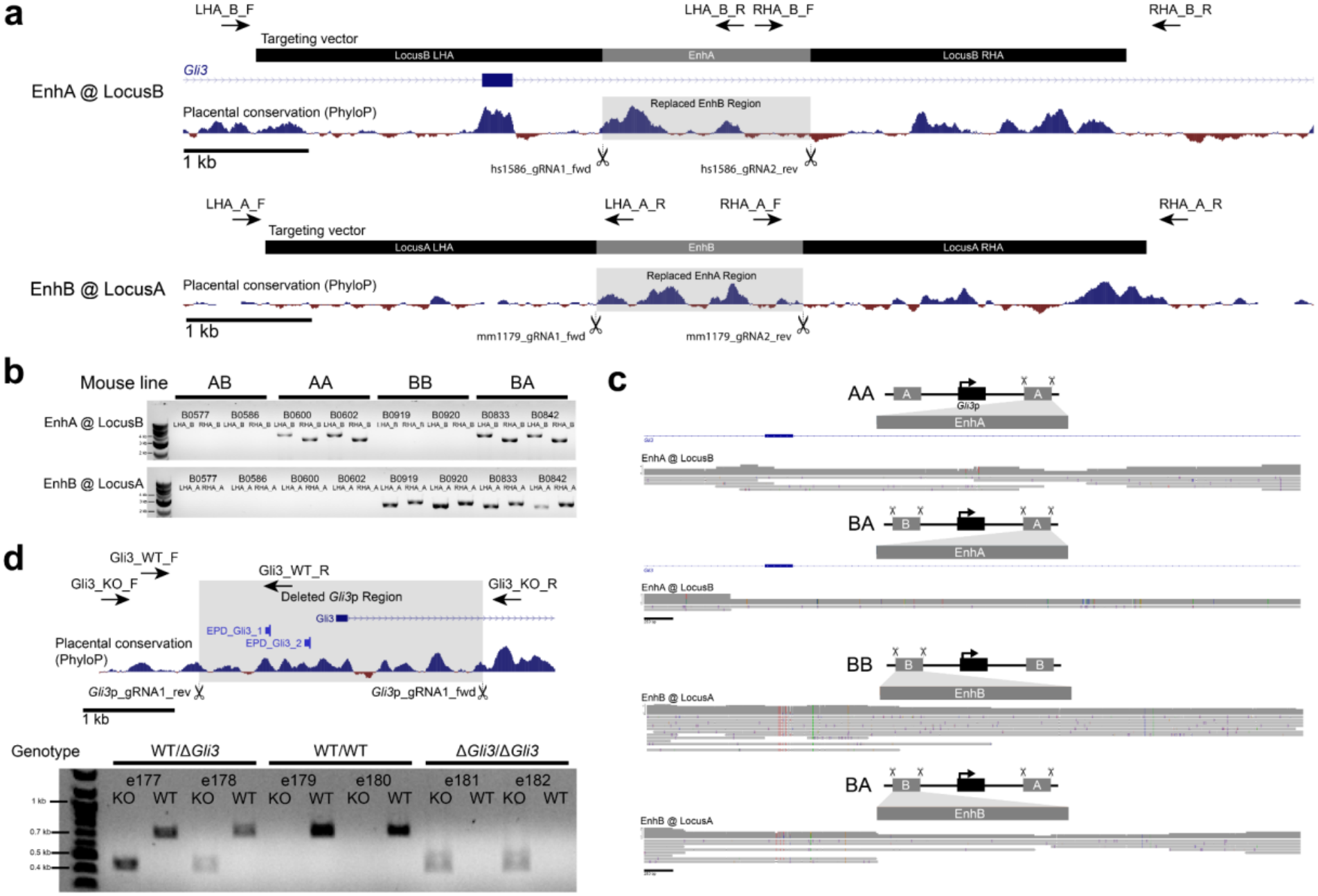
Generation and validation of enhancer knock-in mice at the *Gli3* locus. **(a)** Generation of AA, BB, and BA enhancer knock-in mouse lines via homology-directed repair: knock-in and genotyping design. CRISPR-Cas9 cleavage sites are denoted by scissors. Homozygous BB zygotes were targeted with the EnhA knock-in construct at LocusB to generate BA knock-in mice. Genotyping primer pair locations are schematically indicated by arrows (not to scale). **(b)** Representative gel electrophoresis images confirming detection of EnhA and EnhB knock-in alleles across each enhancer setup. **(c)** Validation of AA, BB, and BA mouse lines by long-read whole-genome sequencing visualized in IGV. **(d)** Generation of Δ*Gli3* mice via non-homologous end joining: knock-out and genotyping strategy. Scissors mark CRISPR-Cas9 target sites, and arrows mark approximate genotyping primer pair locations (not to scale). EPD_Gli3_1 and EPD_Gli3_2 indicate transcription start sites (Meylan et al., 2020). Below, a representative gel electrophoresis image demonstrates resolution of wild-type (WT) and knockout (KO) *Gli3* alleles.

**Supplementary Figure 4:**
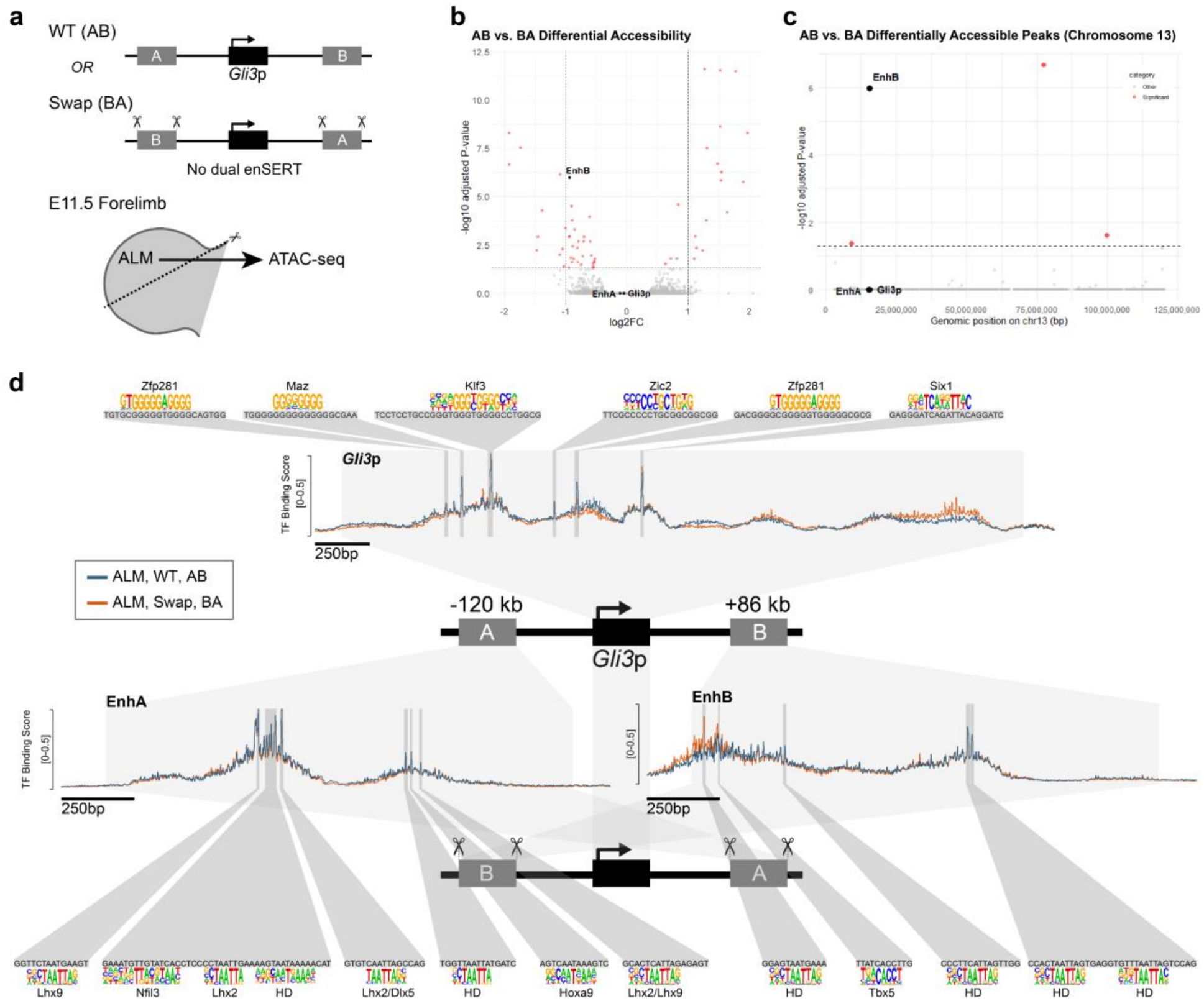
Disrupted enhancer synteny alters chromatin accessibility at enhancers but not transcription factor footprints. **(a)** ATAC-seq was performed on ALM cells microdissected from E11.5 embryos with wild-type (AB, *n* = 2) or swap (BA, *n* = 2) enhancer configurations. ATAC-seq was performed in the absence of the dual-enSERT reporter to prevent ambiguous mapping of reads. **(b)** DESeq2 volcano plot of differential accessibility between ALM-accessible peaks in wild-type (AB) and swap (BA) mice. Enhancer B (EnhB) shows a 0.52-fold reduction in accessibility (*P* = 1.05×10^-6^). **(c)** Significant chromatin accessibility changes across chromosome 13. **(d)** Per-base scPrinter-computed transcription factor binding scores for *Gli3*p, EnhA and EnhB in WT (AB) and Swap (BA) ATAC-seq. Expanded view shows overlap of footprints with HOMER motifs. Transcription factors were filtered for anterior and central limb bud expression in bulk RNA-seq and RNA *in situ* hybridization in Embrys. HD indicates multiple matches for homeodomain family motifs.

**Supplementary Figure 5:**
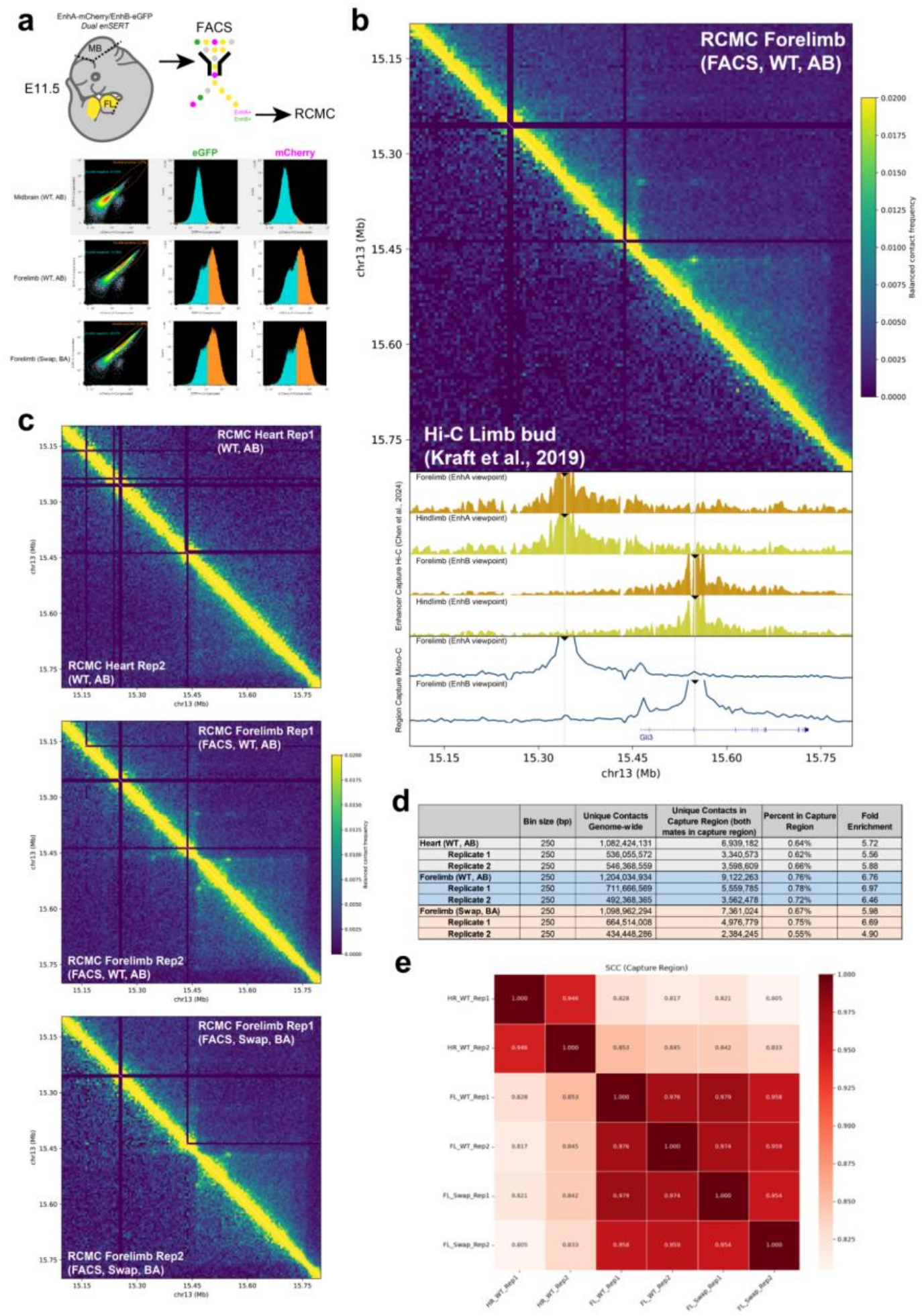
Region Capture Micro-C from FACS-purified ALM cells reveals enhancer-promoter contacts at high resolution. **(a)** Representative FACS gating strategies, showing scatter plots and histograms for EnhA+/EnhB+ and EnhA-/EnhB- populations isolated from wild-type midbrain (WT, AB; negative control), wild-type forelimb (WT, AB), and enhancer-swapped forelimb (Swap, BA). **(b)** Side-by-side contact map comparison (ICE-balanced, 5 kb resolution) of whole-genome limb bud Hi-C (below diagonal) (Kraft et al., 2019) versus FACS-purified forelimb RCMC from the present study (above diagonal). Bottom panels illustrate virtual 4C profiles derived at 5 kb resolution for indicated viewpoints across Enhancer Capture Hi-C (Z. Chen et al., 2024) and Region Capture Micro-C (mm10 coordinates: chr13:15098982-15798982). **(c)** Reproducibility of individual ICE-balanced RCMC biological replicates for each tested condition displayed at 5 kb resolution (mm10 coordinates: chr13:15098982-15798982). **(d)** Table showing number of unique read pairs mapped genome-wide and at the defined captured region. **(e)** Pairwise stratum-adjusted correlation coefficients across samples, determined from captured region-subsetted mcool matrices (10 kb resolution, maximum genomic distance of 1 Mb).

**Supplementary Figure 6:**
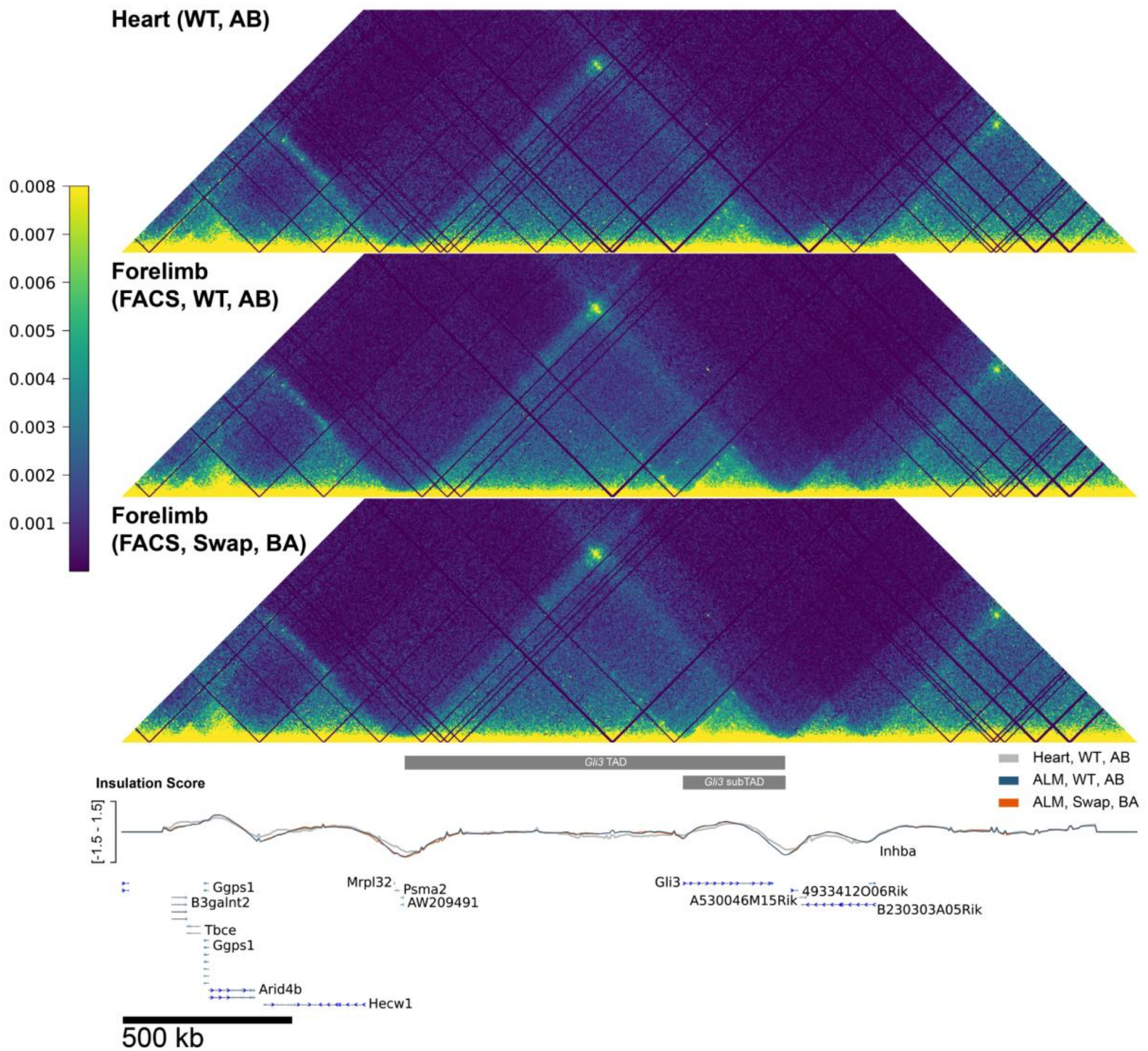
RCMC contact maps of *Gli3* and two neighboring TADs. RCMC contact maps (ICE-balanced, 5 kb resolution, mm10 coordinates: chr13:13805513-16804862) in wild-type heart and forelimb ALM cells and enhancer-swapped ALM cells. Plot showing corresponding insulation scores is shown below.

**Supplementary Figure 7:**
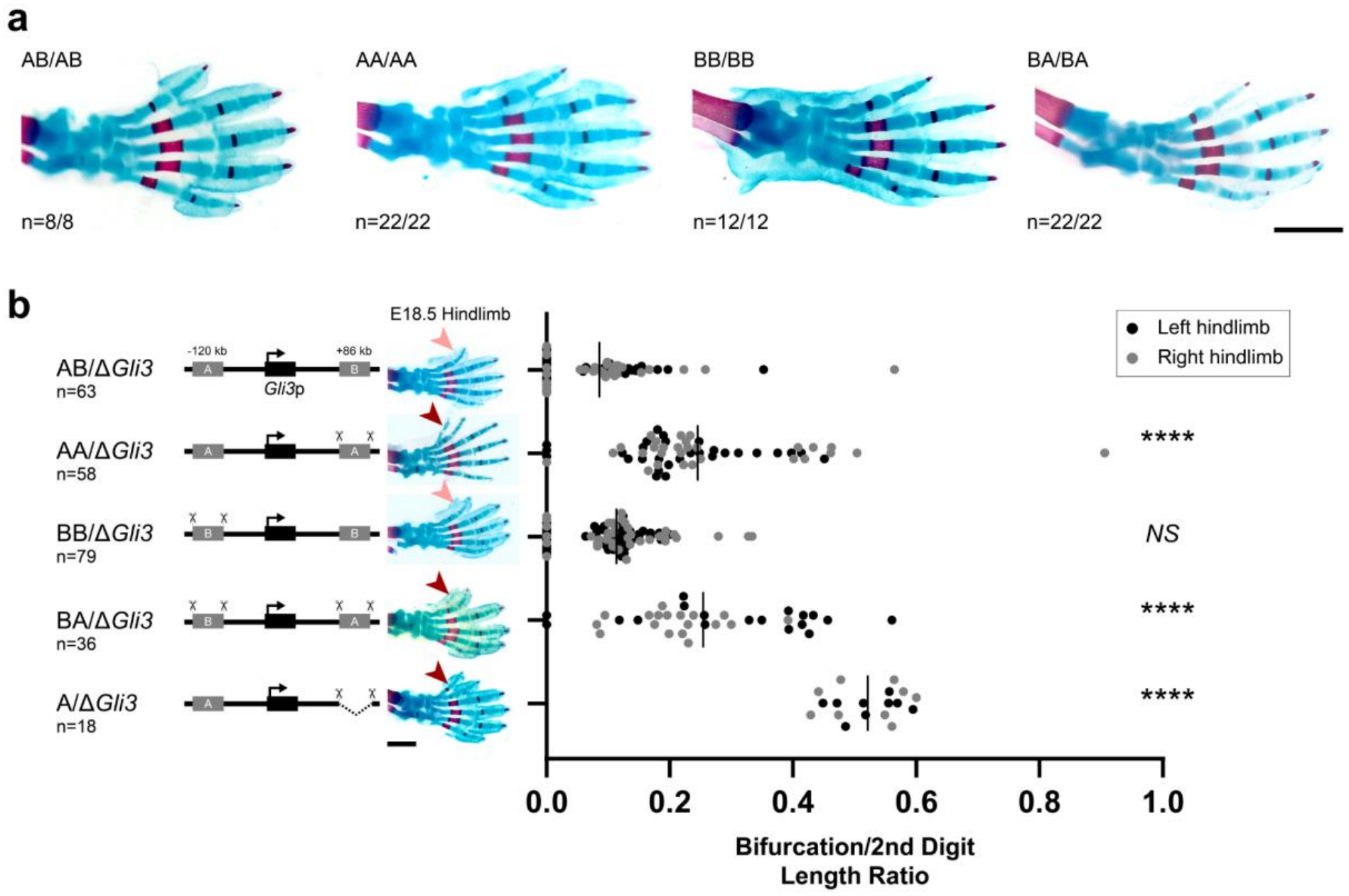
Hindlimb phenotyping in mice with disrupted enhancer synteny. **(a)** Morphological evaluation of E18.5 homozygous mice reveals no gross anatomical abnormalities across all tested enhancer configurations (scale bar, 1 mm). **(b)** Quantitative assessment of hindlimb phenotypes in mice carrying distinct enhancer arrangements on a sensitized Δ*Gli3* genetic background (the Δ*Gli3* allele is omitted from the schematic for clarity). Relative genomic positions of EnhA and EnhB are depicted with respect to the *Gli3* promoter (*Gli3*p). Representative skeletal preparations of E18.5 mouse hindlimbs stained with Alcian blue (cartilage) and Alizarin red (bone) are shown (scale bar, 1 mm). The accompanying plot displays the digit bifurcation length normalized to the length of the second digit. Statistical significance was determined using one-way ANOVA with Tukey’s post-hoc test for multiple comparisons (NS, *P* > 0.05; ****, *P* < 0.0001).

## Supplementary Tables

**Table S1. Experimentally validated mm10 mouse elements and liftOver orthologs.**

**Table S2. Primer sequences for genotyping and gene expression analyses of knock-in and knock-out mouse lines.**

**Table S3. Digit bifurcation measurements for enhancer configurations under genetic sensitization.**

## Notes

### Competing Interest Statement

The authors have declared no competing interest.

